# Chromosomix integrates exploration and analysis of multi-dimensional chromatin data in the web browser

**DOI:** 10.64898/2026.12.03.771293

**Authors:** Jacques Serizay, Manon Perrot, Martial Marbouty, Romain Koszul

## Abstract

Understanding genome regulation requires analyzing epigenomic tracks, chromatin contact maps and three-dimensional models together. Chromosomix is a web-based genome browser that reads these data in place, across formats, without installation or servers, and shows them on one coordinate system, from whole genomes to kilobase bins. Over 30 analyses run in the browser or from the command line, reproduce the results of established tools and process billion-contact maps within minutes.

## Main text

Chromosome conformation capture methods such as Hi-C have shown that genomes fold into loops, domains or compartments in bacteria, archaea and eukaryotes ^1–3^. These structural features are routinely compared with genomic tracks and 3D reconstructions. Yet current tools separate seeing from measuring (**Supplementary Table 1**). Linear genome browsers such as IGV ^4^ and JBrowse2 ^5^ offer limited support for contact maps; contact-map viewers such as HiGlass ^6^, Juicebox.js ^7^ and 3D Genome Browser 2.0 ^8^ rely on a tile server or on a single file format; and platforms that combine 1D, 2D and 3D data, such as the WashU Epigenome Browser ^9^ and Nucleome Browser ^10^, are hosted services designed mainly for consortium data. Meanwhile, quantitative analysis happens in command-line tools and programming libraries (e.g. cooltools ^11^, Juicer ^12^, OHCA ^13^) or in separate graphical interfaces (e.g. HiCExplorer on Galaxy ^14^ or HiCognition ^15^), so comparing features on a contact map with a linear track or a 3D reconstruction often means leaving the browser and writing code.

Chromosomix is a genome browser that runs entirely in a web browser, with no installation, server, data upload or account (**Fig. 1a, Supplementary Table 1**). It also runs offline, as a desktop application or a standalone HTML file, and can be embedded in any web page. It reads files in place from a local disk, private or public cloud storage, or public sources such as 4DN, ENCODE portals and UCSC track hubs. It reads the common formats for linear tracks, contact maps (.cool, .mcool, .scool, .hic, .pairs, HiC-Pro and others) and 3D reconstructions, and shows them on one genomic coordinate system (**Fig. 1b, Supplementary Table 2**). Contact maps can be browsed from compartments spanning a whole genome to the finest bins the file holds, with linear tracks and the 3D reconstruction following the region in view, in one panel or several (**Fig. 1a–c**). Because Chromosomix reads only the region and resolution a view requires, views from a whole genome to a single locus render from local files in under a second, comparable to Juicebox.js and two to five times faster than HiGlass reading files in place without a dedicated tile server (**Supplementary Fig. 1a, Methods**).

**Fig. 1.**
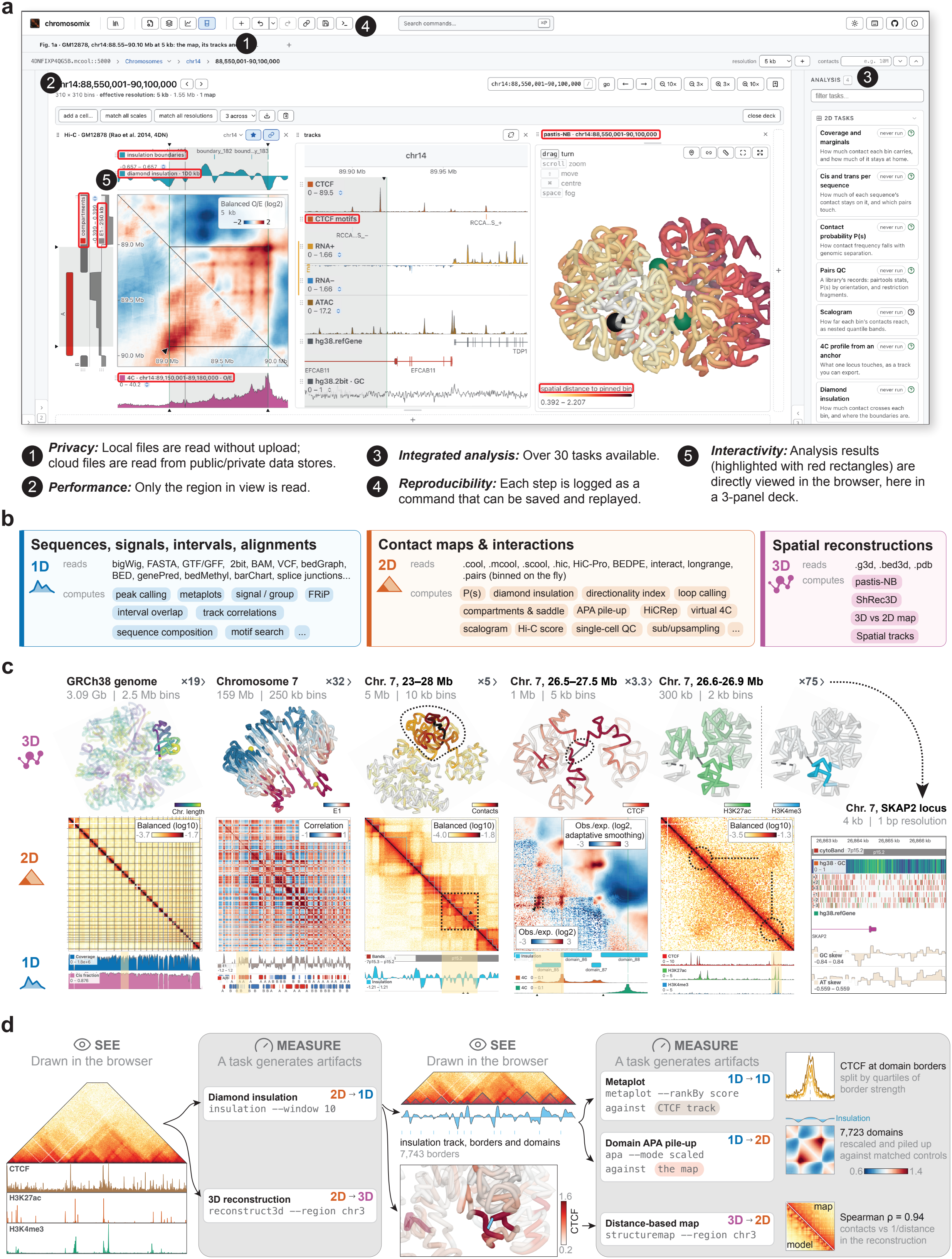
Chromosomix integrates browsing and analysis of 1D, 2D and 3D chromatin data in a web browser. **a**, A Chromosomix session. Left, human GM12878 Hi-C (4.0 billion contacts; upper triangle) and CTCF ChIA-PET (lower triangle) at 5-kb bins (observed/expected scores, log2 scaling, adaptive smoothing), with insulation, boundaries, compartments (E1) and a virtual 4C profile computed from Hi-C in the session. Middle, CTCF ChIP-seq signal and motif (RCCASNAGRKGGCRS) occurrences annotated by Chromosomix, stranded RNA-seq, ATAC-seq, hg38 genes and GC content. Right, a 3D reconstruction of the Hi-C map (pastis-NB ^32^), colored by spatial distance to a pinned bin. **b**, File formats and analyses supported by Chromosomix (see also **Supplementary Tables 2 and 3**). **c**, Human IMR-90 Hi-C (1.0 billion contacts), browsed from the whole genome to the SKAP2 locus. Each column zooms into the window marked in the previous one (yellow shading); rows show 3D reconstructions, contact maps and linear tracks. Except for CTCF, H3K4me3 and H3K27ac, all tracks are computed in Chromosomix. **d**, Browsing and analysis alternate, and results chain across dimensions.

Chromosomix closes the gap between interactive browsing and quantitative analysis: data are analyzed where they are displayed, in a web browser on a laptop (**Fig. 1a,b**). Over 30 analyses span sequences, linear tracks, contact maps and 3D reconstructions, from motif search and de novo peak calling to insulation, compartments, loop detection, aggregate peak analysis and 3D reconstruction (**Supplementary Table 3**). Each result becomes an ordinary track or feature set that the view displays and other analyses take as input, so analyses chain across dimensions: insulation boundaries called on a contact map can be compared with a CTCF ChIP-seq track and used to pile up the domains they delimit, while a 3D reconstruction built from the same map can be colored by the CTCF track and annotated with boundaries (**Fig. 1d**). Every analysis that writes results also runs from the command line; for the ten tasks tested, the browser and the command line wrote identical files (**Methods**).

Chromosomix analyses are faithful to their reference tools, and faster. Under matching settings, analyses with an established command-line counterpart reproduce its output (**Supplementary Fig. 2, Supplementary Table 4**; **Supplementary Table 3** gives the reference settings that reproduce Chromosomix’s defaults). On chromosome 19 of GM12878, Chromosomix calls the same 2,106 CTCF peaks as yapc ^16^ and the same 306 insulation boundaries as cooltools ^11^ (**Fig. 2a,b**), and its pile-ups and metaplots match those of coolpuppy ^17^ and deepTools ^18^ (**Fig. 2c–f**). On a standard laptop, six genome-wide analyses of a 1-billion-contact human Hi-C map (loop calling, insulation, compartments, pile-ups over every loop, P(s) and virtual 4C) took 1.9 min and at most 2.1 GB of memory with Chromosomix’s command-line tool on one thread, and 2.1 min and 2.8 GB in Chromium (**Fig. 2g,h**). Run on one process, cooltools and coolpuppy took 7.7 times as long (14.5 min) and twice the memory (4.4 GB); on four, they still took 5.5–5.9 min and 7.0–7.1 GB. Chromosomix can also be extended with organism-specific analyses: for circular bacterial chromosomes, it quantifies how strongly the two arms are aligned and provides an exploratory arm-aware expected that removes this alignment from observed/expected maps (**Supplementary Note 1, Supplementary Fig. 3; Methods**).

**Fig. 2.**
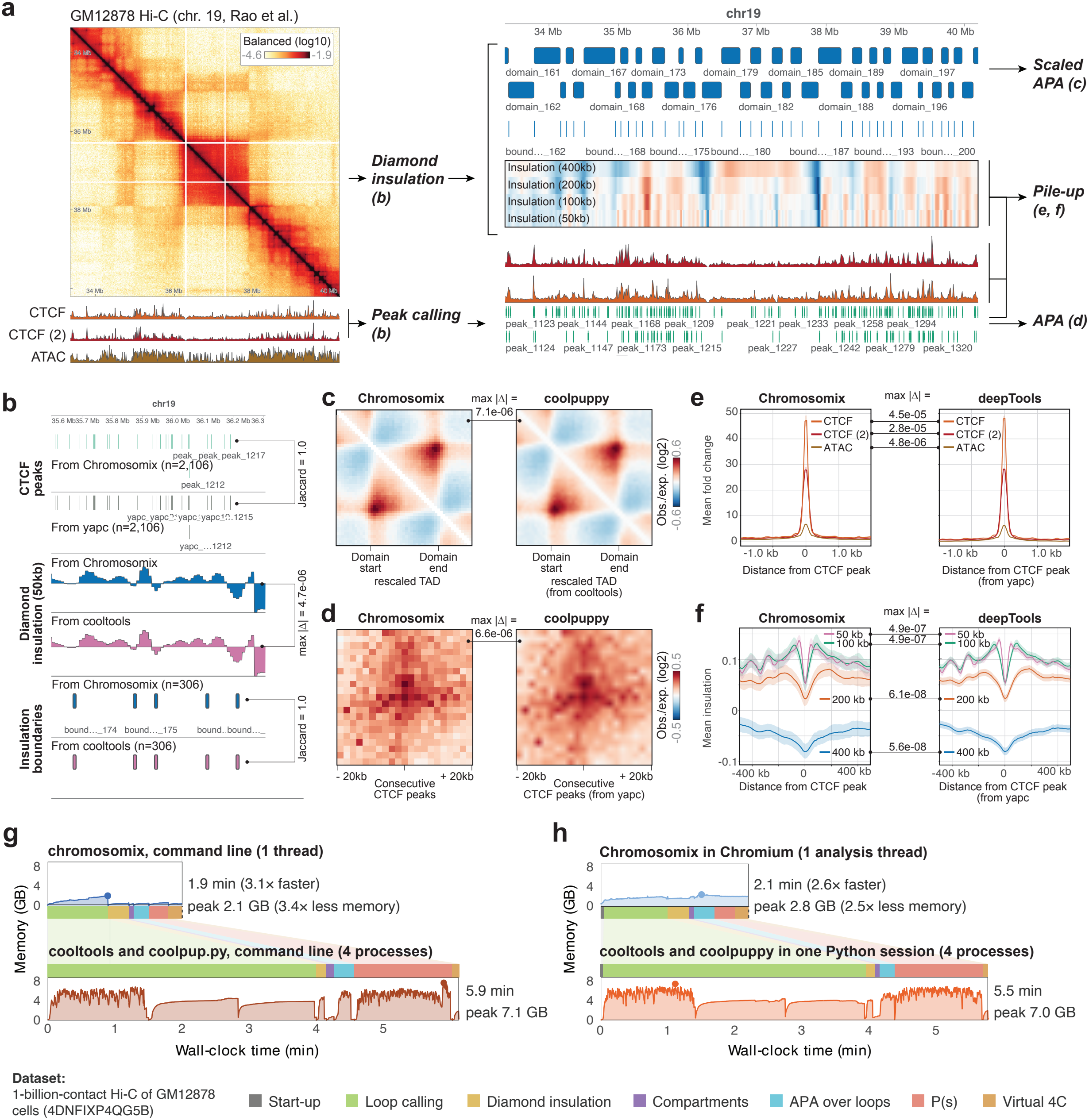
Performance of Chromosomix against reference software. **a**, Analysis chain on GM12878 Hi-C (chromosome 19, 10-kb bins): insulation at four window sizes, boundaries and domains, and CTCF peaks called from two ENCODE ChIP-seq experiments (IDR ≤ 0.05). **b**, Peaks (against yapc), insulation (50-kb window) and boundaries (against cooltools). **c–f**, Chromosomix (left) and reference tool (right): pile-ups (log2 observed/expected) over rescaled domains (**c**) and between consecutive CTCF peaks (**d**; 2-kb bins); metaplots of CTCF and ATAC-seq fold-change (**e**) and of insulation (**f**) around the 2106 CTCF peaks (bands: Chromosomix, 95% bootstrap interval; deepTools, s.e.m.). **g–h**, Memory over wall-clock time for six genome-wide analyses of human 1-billion-contact Hi-C map. **g**, From the command line: chromosomix command line on one thread, and the cooltools and coolpup.py commands on four processes. **h**, In one session: Chromosomix in Chromium, and cooltools and coolpuppy in one Python session on four processes.

With Chromosomix, biologists can turn what they see into quantitative metrics in one place, from bacterial to mammalian genomes. All analysis results and charts can be styled in the browser and exported as PDFs or high-resolution images. Because each step is recorded as a command, a sequence of analyses can be saved and rerun from the command line. A session can be shared as a link that reopens the same views, and cited in a methods section.

## Methods

### Implementation

Chromosomix is a static web application written in TypeScript, with no server component. Each session runs three Web Workers, one reading files, one parsing tracks and one running analyses, so the interface stays responsive during long reads or computations. HDF5-based contact maps (.cool, .mcool and .scool) are read with h5wasm, a WebAssembly build of the HDF5 library (https://github.com/usnistgov/h5wasm); .hic, .pairs and HiC-Pro files with dedicated readers; and bigWig and bigBed files with @gmod/bbi (https://github.com/GMOD/bbi-js), from the JBrowse project ^5^. Each format reader is checked in the test suite against its reference implementation. .hic files are read by both Chromosomix and hic-straw ^12^, on fixtures covering every encoding of versions 7–9 and on a file written by Juicer Tools 1.9.9, cell by cell at all five resolutions, raw and KR-balanced. .pairs files are binned and compared pixel for pixel with cooler ^19^ at four resolutions. HiC-Pro matrices ^20^ are compared with the dense matrix of the cooler they were written from. .scool containers written by cooler.create_scool are compared per cell and summed. Results in this paper were produced with Chromosomix 0.21.0 (commit f2ac3bb).

### Data access

Local files are read in place, without being copied or uploaded. Remote files are read with HTTP range requests, with caching and request merging, from any host that serves byte ranges with cross-origin resource sharing (CORS). These include Amazon S3, Google Cloud Storage, Cloudflare R2, and Dropbox or Google Drive share links. Preconfigured stores give access to IGV reference genomes, the 4DN ^21^ and ENCODE ^22^ portals and any UCSC track hub ^23^; users can add their own stores through a JSON description.

### Multi-resolution genomic data viewer

Every read is scoped to the genomic extent and pixel size of the view, and indexed files such as bigWig tracks or .mcool maps are never loaded in full (bigBed files are the exception; **Supplementary Table 2**). A contact-map block larger than 16,384 x 16,384 cells is aggregated to the finest resolution that fits, so a whole genome is shown at the finest resolution the screen can resolve. A narrower view is re-read, in one bounded read, at the resolution it calls for, down to the file’s native bin size. Multi-resolution files (.bw, .mcool, .hic) are read at the matching level of their resolution ladder, and .pairs files are binned in the browser at user-chosen resolutions. Contacts are shown as raw counts, with the file’s own balancing weights, or normalized in the browser (VC, square-root VC ^24^ or ICE ^25^), optionally as observed/expected. The memory budget of a tab is estimated from the device’s reported memory and shared among the maps on screen. Contact maps export as PNG or image PDF at a chosen resolution, re-rendered rather than captured from the screen; linear tracks and 3D reconstructions export as vector PDF.

### Limitations

Chromosomix holds one block of each map in memory, of at most 16,384 x 16,384 cells, and panning or zooming beyond it waits for the next read. A whole-genome view of a .hic file reads the index and blocks of every chromosome pair, which takes up to 10 s from cloud storage (**Supplementary Fig. 1a**). bigBed, VCF and HiC-Pro files, and FASTA files under 500 MB without an index, are read whole (**Supplementary Table 2**). In the viewer, observed/expected and in-browser normalization are computed over the block in view, so for a region they describe the window rather than the chromosome. The memory budget is three quarters of the memory the browser reports; only Chromium reports it, capped at 8 GB, and 8 GB is assumed elsewhere. Chromium-based browsers are recommended, because Firefox ran analyses 2.8 times slower (median; **Supplementary Table 5**).

### Analysis tasks

The full list of tasks is given in **Supplementary Table 3**. The following are TypeScript implementations of published methods: diamond insulation ^26^, directionality index ^27^, scalogram and Hi-C score ^28^, compartments ^1,11^, loop calling ^11,24^, pattern detection ^29^, stratum-adjusted correlation ^30^, upsampling ^31^, reconstruction of 3D consensus models with pastis-NB ^32^ and ShRec3D ^33^, peak calling and IDR ^16^, aggregated peak analysis ^17^ and metaplots ^18^. Each task declares the data it applies to and the outputs it produces, and is offered only when it can run on the open files. Per-bin outputs are stored as tracks and interval outputs as feature sets, indistinguishable from loaded files, so any output can serve as input to another task. For example, borders called on a map define domains that can be rescaled to a common width and piled up against distance-matched controls.

### Origin and terminus of bacterial chromosomes

Circular chromosomes are treated as such by Chromosomix. Circularity is automatically detected based on contacts between each chromosome’s ends, and can be manually set. The cumulative GC skew, (G − C)/(G + C), is computed in Chromosomix in 5-kb windows with a 1-kb step, and its minimum and maximum are the two candidates for ori and ter ^34^. The terminus is chosen in this order: (1) the candidate nearer the matS sites (GTGACRNYGTCAC, exact matches) when at least ten are found (this applies primarily to enterobacteria ^35^); (2) otherwise, the candidate farther from the parS sites (TGTTNCACGTGNAACA, up to one mismatch) ^36^; (3) failing both, the candidate with the lower Hi-C coverage (5-kb bins fitted with a cubic spline). If no origin is called or entered by hand, the first base of the sequence is used, as complete bacterial genome sequences conventionally start at dnaA. A circular chromosome can be displayed centered on its origin.

### Inter-arm enrichment

Each bin *i* is assigned its signed offset *u*_*i*_ from the origin, measured the short way round the chromosome: its sign gives the arm (replichore) and |*u*_*i*_| the distance from the origin. The enrichment profile is computed on the observed/expected map, whose expected follows the contact decay P(s) of the circular chromosome.

Cells joining the two arms (top right quadrant of a ori-centered square contact map; *u*_*i*_·*u*_*j*_ < 0) are kept if they lie within *b* bins of the secondary diagonal (||*u*_*i*_| − |*u*_*j*_|| ≤ *b*; *b* = 2 by default) and at least *2b + 2* bins from the main diagonal. These cells are averaged by distance from the origin, (|*u*_*i*_| + |*u*_*j*_|)/2, which gives the enrichment profile (**Supplementary Fig. 3c–e**,**g**).

### Detrending of secondary diagonal

The arm-expected value models the main and secondary diagonals together. For bins *i* and *j*, Δ = ||*u*_*i*_| − |*u*_*j*_|| is their separation when both lie on the same arm (*u*_*i*_ . *u*_*j*_ > 0), and their distance from the secondary diagonal when they lie on opposite arms (*u*_*i*_ . *u*_*j*_ < 0). Σ = |*u*_*i*_| + |*u*_*j*_| places the pair along the ori–ter axis. The arm-expected value of a cell is the mean of all cells of the same kind (same arm or opposite arms) with the same Δ and with Σ within a window of *w* bins (default *w* = 50, that is 400 kb at 8-kb resolution). It is computed as a box filter over Σ bucketed in steps of *w/4*; *w* = 0 averages over the whole chromosome. Cells without a value, such as those of bins filtered out by balancing, are left out of these means. The window thus lets the expected follow the gradual loss of alignment from ori to ter, but not the faster alternation of compartments. Where the two diagonals cross, near ori and ter, pairs close along the DNA are averaged with pairs that are not, so observed/arm-expected values within about one window of either point are less reliable. Arm-detrended (i.e. observed/arm-expected) maps are then analyzed like any other map. The sign of E1 can be fixed so that E1 correlates positively with gene density, a chosen track or GC content; GC content was not used to sign E1 in **Supplementary Fig. 3**, where E1’s sign is arbitrary and E1 > 0 names the larger set.

### Gene Ontology enrichment of PAK genomic partitions

Two genomic partitions (E>0 and E<0) of the *P. aeruginosa* PAK chromosome were called with Chromosomix on the arm-detrended map at 8kb. Each gene was assigned to the partition containing its midpoint. GO annotations were taken from the RefSeq GAF of PAK assembly (GCF_902172305.2, NZ_LR657304.1). Annotations were matched to locus tags through the assembly feature table provided by NCBI (https://ftp.ncbi.nlm.nih.gov/genomes/all/GCF/902/172/305/GCF_902172305.2_Pseudomonas_aeruginosa_PAKAF/). Enrichment of A genes and of B genes was tested separately for each ontology with a one-sided hypergeometric test (clusterProfiler 4.21.4 ^37^). The background was all annotated genes in *P. aeruginosa* PAK strain. Terms annotating 5–500 genes were tested, P values were adjusted by Benjamini–Hochberg, and terms with adjusted P < 0.05 were kept.

### Command-line interface and reproducibility

Every analysis task that writes results is also available from the command line through the chromosomix command (**Supplementary Table 3**), which runs the same analysis and file-writing code as the browser, with the same parameters. A console in the browser records each analysis as its equivalent command; the log is kept locally for 7 days or 500 commands. Parity between the browser and the command line is tested in Chromium, Firefox and WebKit by a notebook continuously rendered with every release (https://chromosomix.app/parity/, and archived at Zenodo, doi: 10.5281/zenodo.23799567). Ten tasks are run in the web application, driven in headless browser, on yeast Micro-C (GSE151553, 1.6 kb) and ATAC-seq (GSM8640701): insulation, compartments, P(s), coverage, virtual 4C, loop calling, aggregate peak analysis, motif search, peak calling and metaplot. Every file the application exports for each run (TSV, BED, BEDPE, bedGraph and bigWig) is saved. The command the console recorded for that run is then run as written with the command-line tool. bigWig files are compared byte for byte, and text files line for line, leaving out the commented provenance header. With version 0.21.0, all 57 output files were identical. Firefox was on average 2.7-fold slower than Chromium, most for peak calling. Each task took about as long in the Chromium browser (0.1–4.9 s, from dispatch to result) as from the command line (0.5–2.5 s, start-up included). Sessions can be shared as session files, or as links that carry the session in the URL fragment, which browsers do not send to servers; a link can also point to a session file stored online. The Chromosomix panels of **Figs. 1 and 2** reopen from https://chromosomix.app/v/f2ac3bb/?config=s3://rsglab-data/demo/store/chromosomix_paper/Chromosomix_paper.chromosomix.json.

### Software development and testing

Chromosomix is developed on GitHub (https://github.com/js2264/chromosomix/), and changes are merged through pull requests. Its intended behavior is specified in SPECS.md. The test suite Vitest covers file readers, renderers and analysis tasks, and compares readers and analyses with golden outputs produced with the reference Python packages (for example cooler, cooltools, pyBigWig or chromosight), and subsampling and normalizations with outputs that cooler and cooltools regenerate on every run. The test suite holds about 8,500 tests in 572 files and covers 80.7% lines. Continuous integration (GitHub Actions) runs the type checks, the tests and the builds on every pull request and every push to the main branch. Each pull request is deployed as a preview. When a version is increased, CI requires the type checks and tests to pass, the changelog to be updated and the desktop applications and standalone HTML file to build. The command line is then published to npm, and CI renders three notebooks (validation, timings and parity) again. As a static application, Chromosomix is served at no cost from GitHub Pages. Every release remains available as a pinned build, and the archived standalone file runs without the site, so sessions cited in papers keep working even if development stops.

### Maintenance and stability

Semantic versioning is used to manage Chromosomix release cycles. Changes and deprecations are listed in CHANGELOG.md. Tasks and their flags, output formats and session files stay compatible within a major version, starting at 0.17.0. Every release is served as a pinned build at https://chromosomix.app/v/<commit>/ and archived as a standalone file on Zenodo, so a session cited in a paper reopens in the version it was made with. Contributions are made through issues and pull requests, as described in CONTRIBUTING.md. J.S., the lead maintainer of Chromosomix, holds a permanent position in the Spatial Regulation of Genomes unit, and other lab members also have release rights.

### Task validation against reference implementations

Each task with a reference implementation (**Supplementary Table 3**) was run on the same input as its reference, with matching parameters (**Supplementary Table 4**). Values were compared by their largest absolute or relative difference, and calls such as boundaries, peaks, loops and motif sites by identity. Most tasks reproduce their reference exactly: the same calls, and values agreeing to float32 precision, in which Chromosomix stores and writes them (sums are accumulated in double precision) (**Supplementary Fig. 2**). Where the reference draws at random (pile-up controls, overlap shuffles, IDR ties), Chromosomix’s results fall within the reference’s own seed-to-seed spread. Given the same seed, Chromosomix and pastis produced reconstructions whose pairwise distances agreed at Spearman’s ρ = 0.978–0.993 within chromosomes and 0.90–1.00 between them, closer than two pastis runs with different seeds (0.940–0.948 and 0.50–0.57), and were considered to be equivalent. Tasks without a reference implementation (scalogram, Hi-C score, model versus map, spatial tracks, inter-arm enrichment, ori and ter calling) are tested in the test suite on synthetic inputs with known answers. Contact-map tasks were validated on maps of yeast (Micro-C, 800 bp and 12.8 kb), chicken (100 kb), mouse (10, 50 and 100 kb) and human GM12878 (Hi-C, 2 and 10 kb) (**Supplementary Table 4**). The notebook that runs every comparison, with its commands, versions and outputs, is at https://chromosomix.app/validation/ (archived at Zenodo, doi: 10.5281/zenodo.23799567). On every push and pull request, the test suite compares every reader and analysis with golden outputs of the reference packages (see **Software development and testing**). The validation notebook reruns every comparison, at the reference versions it pins, with every release, and a weekly job reruns them against the latest release of each reference package. This ensures that any divergence between Chromosomix and the reference implementations is caught automatically rather than going unnoticed.

### Task and visualization benchmarks

Analysis tasks were timed from the command line (Node.js 24.21.0) on a virtual machine with AMD EPYC 9V45 (4 cores) and 16.8 GB of RAM, running Linux 6.17 (x86-64) (**Supplementary Fig. 1b,c**). Each task and its reference were run four times as fresh processes, alternating which of the two ran first. Chromosomix ran on one thread, and references were given 4 threads where supported. Each run was timed from the launch of its process to its exit, and recorded CPU time (user and system, including child processes), wall-clock time and peak resident memory. Per-task values are arithmetic means of the four runs, and fold changes are summarized as geometric means across comparisons. Times therefore include start-up: launching Node.js and loading Chromosomix, or launching Python and importing the reference packages. A user running either command pays this cost, and it does not drive the speed-ups: the five largest gains (track correlation, interval overlap, loop calling, APA plots, and motif search) come from comparisons in which the reference ran for 20 s to several minutes. For the same task, P(s), the memory saving grows with the input, from 5-fold on yeast Micro-C at 800 bp to 49-fold on mouse Hi-C at 10 kb (**Supplementary Fig. 1b,c**).

Rendering was timed on the same machine in Chromium 141.0.7390.37 driven by Playwright 1.56.1 (**Supplementary Fig. 1a**). Each view showed one contact map and one track at a fixed resolution. It was timed from the moment the viewer was handed the files and the view to the viewer’s own signal that the picture was finished, in a fresh browser context, four times per view. Files were read from local disk, with the page cache emptied before each run, or from Amazon S3: 4DN’s open-data bucket (us-east-1) for chicken and mouse, and eu-west-3 for yeast. Juicebox.js 4.11.0 read the same .hic files, and HiGlass 2.3.5 served the same .mcool files through higlass-python 1.2.1 and clodius 0.22.2. From cloud storage, whole-genome views of .hic files take up to 10 s (**Supplementary Fig. 1a**) because a .hic stores each pair of chromosomes as a separate indexed matrix and Chromosomix has to read every pair’s index and blocks. HiGlass was run through higlass-python, which tiles .mcool files on the fly with clodius in a local process. This is how a user would explore their own files, local or in cloud storage, without deploying a HiGlass server or ingesting tilesets. We did not benchmark a production HiGlass server that serves pre-ingested tilesets from storage close to the data, which may render faster. The notebook that runs every viewer measurement is at https://chromosomix.app/viewers/ (archived at Zenodo, doi: 10.5281/zenodo.23799567).

### Laptop benchmarks

Laptop measurements were made on a MacBook Pro 2021 (Apple M1 Pro, 10 cores, 16 GB of RAM; macOS 14.6.1; Node.js 24.14.0), with cooler 0.10.4, cooltools 0.7.1, coolpuppy 1.1.0 and bioframe 0.8.0. On the command line, the operating system recorded each run’s wall-clock time, CPU time and peak resident memory. In the browser, the time is the app’s own, from dispatch to result. The memory is that of the browser’s processes, sampled every 0.2 s, and includes the app itself. For **Fig. 2g,h**, six analyses were run one after the other over the whole genome of human IMR-90 Hi-C (4DNFIJTOIGOI; 1.08 billion contacts). The genome-wide analyses were loop calling (10kb), diamond insulation (10 kb, 100-kb window), compartments (250 kb, phased by GC content), aggregate peak analysis (10 kb, ±50 kb) over every called loop, P(s) (10 kb) and virtual 4C from the bin holding the MYC transcription start site (10 kb). They were run five ways (**Supplementary Table 5**):

- by Chromosomix on one thread from the command line;
- by Chromosomix in Chromium;
- by the cooltools 0.7.1 and coolpup.py 1.1.0 commands on four processes;
- in one Python session that imported each package once, on four processes;
- in the same Python session on one process.

All runs annotated identical sets of 9,290 loops and 8,696 boundaries, and produced matching compartments, E1-E3 eigenvectors, P(s) and v4C profiles, and APA pixel intensities, to within float32 precision. The notebook that runs these measurements is at https://chromosomix.app/laptop/.

On the same machine, 23 other genome-wide analyses were also run once each: from the command line, in Chromium 141.0.7390.37, in Firefox 142.0.1, and in WebKit 26.0 (Playwright 1.56.1). Their inputs were the IMR-90 map, mouse Hi-C (4DNFIOZ1TRUS; 69 million contacts), yeast Micro-C from 50 bp to 12.8 kb (GSE151553), mouse ATAC-seq (4DNFIIY4QW2D and 4DNFITBRHVZE), and the mm10 sequence and RefSeq genes (**Supplementary Table 5**). From the command line, 22 took under a minute (peak calling with IDR took 1.7 min), and none used more than 2.0 GB. Five Hi-C analyses took 1.9 to 5.9 times longer on the human map than on the mouse map, which has 16 times fewer contacts. In Chromium, analyses took as long as from the command line (median ratio 1.0). They used 2.1 times its peak memory, mostly the app itself: a run added a median of 0.24 GB to the page. Firefox took 2.8 times as long as Chromium (median). The notebook that runs these measurements is at https://chromosomix.app/laptop/.

### Use of AI tools

Chromosomix was developed with the assistance of the large language models Claude Opus 5 and Claude Opus 5.5 (Anthropic), used through the Claude Code command-line tool. Code changes proposed by the models were committed to a separate branch. They were merged only after every commit had been reviewed manually and continuous integration had passed: type checks, the test suite with its golden outputs from reference packages, and builds (see ***Software development and testing***). Analyses with a reference implementation were also compared with it on the same data (**Supplementary Table 4** and https://chromosomix.app/validation/). The same models were used to correct the grammar and syntax of the manuscript. The authors take full responsibility for the code and the text.

### Code availability

Chromosomix runs in all modern web browsers at https://chromosomix.app, can be installed from there as a progressive web application (PWA), and can be embedded in any web page with an iframe. Each release is also distributed at https://github.com/js2264/chromosomix/releases as a desktop application for macOS and Linux and as a single self-contained 15 Mb HTML file that runs without network access. For online access on Windows, we recommend using the web application. Chromosomix command-line interface is published to npm with every release as the chromosomix package (Node.js 22.12 or later). Source code is released under the GNU General Public License v3.0 or later at https://github.com/js2264/chromosomix. Widgets for Python (an anywidget for Jupyter Notebook, VS Code, Google Colab and marimo) and for R (an htmlwidget for R Markdown, Quarto, RStudio and Shiny) embed the viewer and drive it from code. Files on the user’s machine are served to the viewer from the Python kernel or the R session, read by byte range. Both are distributed in the Chromosomix repository (widgets/python and widgets/r). The version used in this paper (0.21.0, commit f2ac3bb) is archived at Zenodo as a standalone HTML file (archived at Zenodo, doi: 10.5281/zenodo.23799567). It remains available as a pinned build at https://chromosomix.app/v/f2ac3bb/ and from the command line as npx chromosomix@0.21.0. The web application is otherwise deployed continuously from the main branch and will remain freely accessible. A guided tutorial is offered on the landing page and walks the user through a session on 4DN data. Contribution guidelines are in CONTRIBUTING.md. Versioned user documentation is available at https://doc.chromosomix.app.

## Data availability

All datasets analyzed in this study are publicly available from the sources below. Files from the 4DN data portal (https://data.4dnucleome.org ^21^) or from the ENCODE data portal (https://www.encodeproject.org/search/ ^22^) are given by file accession. **Fig. 1a:** 4-billion-contact Hi-C of GM12878 cells (mcool file, 4DN 4DNFIXP4QG5B ^24^) side by side with CTCF ChIA-PET (hic file, ENCODE ENCFF749VGE ^38^) (both shown with adaptive smoothing), CTCF fold-change over input (ENCFF734CUT ^38^), stranded RNA-seq signal (4DNFII24TDJD and 4DNFIX1T17KG ^39^), ATAC-seq signal (4DNFIJU9H3YV ^40^). **Fig. 1c,d:** 1-billion-contact Hi-C of IMR-90 cells (4DNFIJTOIGOI ^24^), ChIP-seq of H3K27ac (ENCFF699OAR), H3K4me3 (ENCFF376ZIM), and CTCF (ENCFF105FHL). **Fig. 2a–f:** The GM12878 Hi-C of **Fig. 1a**, chromosome 19; CTCF ChIP-seq tracks, fold change over control (ENCODE ENCFF734CUT and ENCSR000DRZ); and ATAC-seq, fold change over control (ENCFF487LOB). **Fig. 2g:** 1-billion-contact Hi-C of IMR-90 cells (mcool file, 4DN 4DNFIJTOIGOI ^24^).

**Supplementary Fig. 1:** Micro-C of *Saccharomyces cerevisiae* in G2/M (GEO GSE151553, GSE151553_A364_merged.mcool and .hic files ^41^). Dilution Hi-C of chicken DT40 cells in G2 (4DNFIH8L6WON ^42^). In situ Hi-C of mouse trophoblast stem cells (4DNFIOZ1TRUS ^43^). **Supplementary Fig. 2 and Supplementary Table 4:** The yeast, chicken and mouse maps of **Supplementary Fig. 1**. Dilution Hi-C of DT40 cells in prometaphase (15 and 60 min; 4DNFITBCUX56 and 4DNFIIML46E5 ^42^). ATAC-seq of mouse ES cells (4DNFIIY4QW2D and 4DNFITBRHVZE ^43^). Diamond insulation score from in situ Hi-C of E14Tg2a mouse ES cells (4DNFIUJ5CJVN ^44^). mm10 sequence and RefSeq genes from UCSC (copies from AWS iGenomes). **Supplementary Table 4** gives the download address of every file. **Supplementary Fig. 3:** Hi-C of *Cupriavidus necator* N-1 (SRA SRR37705178 ^45^); Hi-C of *Bacillus subtilis* PY79 (GEO GSE85612 ^46^); Hi-C of *E. coli* MG1655 (SRA PRJNA844206 ^47^); Hi-C (SRA SRR35511902 ^48^) and RNA-seq (GEO GSE76513 ^49^) of *Pseudomonas aeruginosa* PAK. **Supplementary Table 5**: *in situ* Hi-C of human IMR-90 cells (4DNFIJTOIGOI ^24^), and the mouse Hi-C, yeast Micro-C, mouse ATAC-seq, mm10 sequence and RefSeq genes listed above. **Browser–command-line parity**: the yeast Micro-C above, the sacCer3 sequence from UCSC, and ATAC-seq signal and peaks of *S. cerevisiae* W303 carrying a *Mycoplasma mycoides* chromosome (GEO GSM8640701 ^50^).

## Acknowledgements

Chromosomix went through many successive versions before reaching the one described in this report. We thank all the members of the Spatial Regulation of Genomes unit (Institut Pasteur) for testing each of them extensively on their own data; their feedback drove the refinements of every release.

## Fundings

This research is supported by a grant from the French government, managed by the Agence Nationale de la Recherche under the France 2030 program (ANR-23-CHBS-0002), and by an ANR grant (ANR-25-CE12-6108-03) to RK. M.P. is supported by a grant from Fondation pour la Recherche Medicale (FDT202604051494).

## Author contributions

Conceptualization: J.S., M.M.; Methodology: J.S.; Software: J.S.; Validation: J.S., M.P., M.M., R.K.; Formal analysis: J.S.; Resources: M.M.; Supervision: J.S., R.K.; Investigation: J.S., M.M.; Data curation: M.M., J.S.; Visualization: J.S., M.P.; Writing – original draft: J.S.; Writing – review & editing: J.S., R.K.; Project administration: J.S., R.K.; Funding acquisition: R.K.

## Competing interests

The authors declare no competing interests.

## Rights and permissions

A CC-BY public copyright license has been applied by the authors to the present document and will be applied on all subsequent versions up to the Author Accepted Manuscript arising from this submission, in accordance with the grants’ open access conditions.

## Supplementary information

### Supplementary notes

#### Supplementary Note 1 | Example workflow: exploring chromosome organisation in bacterial Hi-C data

*This note illustrates how Chromosomix can be used to explore bacterial Hi-C datasets end to end, from loading the contact map to detrending and partitioning. The analysis is meant to demonstrate the workflow*.

In many bacteria, SMC complexes loaded at parS sites near the origin of replication (ori) hold the two chromosome arms together as they travel towards the terminus (ter) ^2,46,51^. Loci equidistant from ori on opposite arms then contact each other, and the contact map shows, beside its main diagonal, a secondary diagonal through ori. The usual expected signal, which averages each diagonal of the map, does not model it. Every diagonal crosses the secondary one, so at long range the expected is inflated, and the decay over the whole chromosome lies above the decays within and across arms. Observed/expected maps are then dominated by the aligned arms, and the leading eigenvector of their correlation (E1) follows the arm alignment rather than any other structure (**Supplementary Fig. 3a**).

To help users explore such maps, Chromosomix provides an arm-aware variant of the expected signal. Each bin is placed in the frame of the two arms by its signed offset from *ori*. Each contact is then compared with contacts of its own kind: pairs on the same arm by their separation along it, and pairs on opposite arms by their distance from the secondary diagonal (**Supplementary Fig. 3b**). The comparison is made within a window along the ori–ter axis that follows the progressive loss of alignment from *ori* to *ter* (**Methods**). This is a simple adaptation of standard distance-decay normalization. We provide it as an exploratory option and have not benchmarked it against simulated maps with a known answer. Its output depends on the *ori* position and on the window size, which users can manually set. The following sanity checks suggest that the option behaves as expected in species with or without arm alignment:

- On *Cupriavidus necator* chromosome 1, the arm-expected map reproduces both diagonals (**Supplementary Fig. 3a**). As expected, when normalized by this arm-expected background, the inter-arm enrichment is about zero along the whole arm (**Supplementary Fig. 3c**). This results in the secondary diagonal disappearing from observed/arm-expected, and the correlation map and E1 no longer outlining the arms (**Supplementary Fig. 3a**).
- In *Escherichia coli*, whose condensin, MukBEF, does not align the arms with each other, we observed a weak inter-arm enrichment score along arms (**Supplementary Fig. 3d**).
- In *Bacillus subtilis* lacking ParA and ParB (*ΔparAB*), we observed a strong decrease of inter-arm enrichment (**Supplementary Fig. 3e**). After ParB is induced, alignment appears near ori and spreads towards ter within 45 min as SMC complexes travel along the arms (**Supplementary Fig. 3f,g**), with a rate of around 50 kb/min (measured using the slope of how far the enrichment reaches against time), consistent with previous measurements ^46^. The inter-arm enrichment profile is thus consistent with known biology in these examples. In addition, in *B. subtilis ΔparAB*, where the arms are not aligned, E1 computed with the arm-expected and with the usual expected agree (Pearson’s *r =* 0.87). This is consistent with detrending removing the inter-arm alignment without adding obvious structure.

As an example of the full workflow, we applied these steps to Pseudomonas aeruginosa, in which SMC-ScpAB aligns the two chromosome arms ^52^. After arm-aware detrending, the correlation map of its chromosome shows a plaid pattern along its whole length (**Supplementary Fig. 3h**), as previously shown without arm-aware detrending on a section of the chromosome’s left arm ^48^. The sign of its first eigenvector (E1) splits the chromosome into 122 segments, 61 of each sign, covering 4.70 Mb (E1 > 0) and 1.70 Mb (E1 < 0) (**Supplementary Fig. 3i**). Contacts within the E1 > 0 set are 1.4-fold their expected, those within the E1 < 0 set 0.93-fold, and those between the two sets 0.8-fold (**Supplementary Fig. 3i, inset**). The smaller E1 < 0 set is GC-poorer, and located at the periphery of a 3D reconstruction of the map (**Supplementary Fig. 3j–l**). Genes within this set are highly transcribed and enriched for the ribosome, ribosome biogenesis, RNA processing and tRNA metabolism, and in the respiratory chain (**Supplementary Fig. 3m**,**n**). The E1 < 0 set may therefore mark highly transcribed loci, which form domain boundaries in other bacteria ^2,47,53^. These outputs illustrate how Chromosomix supports hypothesis generation: a pattern seen on the contact map can be turned into a partition and then compared with sequence, 3D and transcription data in the same session. They should however not be read as evidence for a specific domain structure in *P. aeruginosa*. Whether this partition relates to transcription, and whether similar partitions occur in other bacteria, would require dedicated analyses.

### Supplementary figure legends

**Supplementary Fig. 1** | **Chromosomix is faster and lighter than the reference packages. a**, Time from handing each viewer a contact map and a track to its finished picture, for three genomes (yeast, chicken, mouse) at four views each (whole genome, chromosome, region, locus). Each view is drawn at a resolution that puts 321–546 bins on screen, from files read on local disk or in cloud storage. Chromosomix reads .hic and .mcool files, Juicebox.js reads .hic and HiGlass reads .mcool. Dots, four runs; bars, medians. Juicebox.js draws no whole-genome view at these resolutions and only part of each chromosome, which explains its shorter times there; the yeast .hic stores no 200-bp resolution. **b**, CPU time, wall-clock time and peak resident memory of 25 analyses, each run on the same data by Chromosomix on one thread (blue) and by its reference tool on up to four processes (orange). Analyses are grouped by the dimension of their input: 1D (tracks, intervals, sequence), 2D (contact maps) and 3D. CPU time sums every process and thread. Dots, four runs; bars, means. **c**, Wall-clock speed-up and peak-memory saving of Chromosomix over the reference tool for each comparison in **b**. Over all 39 comparisons in the timing notebook, Chromosomix is 3.0-fold faster (wall-clock time; 4.1-fold in CPU time), with 2.8-fold less peak memory compared to reference tools (https://chromosomix.app/timings/).

**Supplementary Fig. 2** | **Chromosomix reproduces the results of reference packages**. Each panel compares Chromosomix (blue) with the tool it reproduces (orange) on the same data. Scatter plots show Chromosomix’s values against the reference’s, with the identity line dashed; where values are many, they are binned in hexagons, darker where more fall, with their number and Pearson’s r. Profiles overlay Chromosomix’s curve (dashed) on the reference’s. **a–h**, 1D analyses. **a**, Peak calling: -log10 IDR of the 5,666 peaks called at IDR ≤ 0.05 from two mouse ATAC-seq replicates on chr19, against yapc. **b**, FRiP: signal of every ATAC-seq peak and promoter on chr19 in both replicates, against the exact sum from pyBigWig. **c**, Metaplot: every bin of every row of ATAC-seq signal ±2 kb around RefSeq TSSs, against deepTools computeMatrix. **d**, Signal by group: mean ATAC-seq signal of every stretch (≤ 10 kb) of chr19, grouped by compartment (A, B and the rest), both replicates, against pyBigWig. **e**, GC skew of mm10 in 10-kb bins, against Biopython. **f**, GC content along chr11 (30–40 Mb), against bioframe. **g**, WGATAR motif sites per Mb along chr19, both strands, against seqkit. **h**, Pearson and Spearman coefficients between three chr19 tracks (two ATAC-seq replicates and insulation) over 100-bp, 1-kb and 10-kb windows, against deepTools multiBigwigSummary and plotCorrelation. **i–w**, 2D analyses, mouse Hi-C unless stated. **i, j**, Diamond insulation (10 kb, 100-kb window): prominence of every boundary both tools call, against cooltools’ boundary strength (i), and insulation along chr11 (j). **k, l**, Directionality index (50 kb, 2-Mb window), against domaincaller: every bin, on symmetric-log axes (k), and along chr2 (l). **m, n**, Compartments (100 kb, phased by GC content), against cooltools: |Pearson r| between the two tools’ E1 on each chromosome (m), and E1 along chr1 (n). **o**, Saddle strengths of every chromosome (AA and BB, circles; AB, triangles), against cooltools. **p, q**, Total coverage of every 10-kb bin (p) and along chr11 (q), against cooltools, less each bin’s diagonal pixel. **r**, Contact frequency against genomic separation (P(s), 10 kb), Chromosomix (points) against cooltools’ expected over the same distance bands (line). **s**, −log10 q-value of every loop both tools call (10 kb), against cooltools dots. **t**, HiCRep stratum-adjusted correlation coefficients between three chicken Hi-C maps (100 kb), for every pair and every chromosome of at least 5.1 Mb, against hicrep. **u**, Virtual 4C from the Sox2 viewpoint: balanced contacts of every 10-kb bin within 1 Mb, against cooltools. **v**, Aggregate peak analysis at 2,515 loops (10 kb, ±50 kb): relative difference between Chromosomix’s and coolpuppy’s pileups at every cell, raw and observed/expected (O/E), with every loop included. **w**, Boost-HiC upsampling (100 kb): every cell of chr1, chr11 and chr19, against Boost-HiC. **x**, 3D reconstruction (pastis-NB) from yeast Micro-C (12.8 kb): Spearman’s ρ between pairwise distances, within and between chromosomes, comparing Chromosomix’s reconstruction with pastis’s from the same seed (blue), and two pastis reconstructions from different seeds (orange).

**Supplementary Fig. 3** | **Inter-arm alignment and arm-aware detrending in bacteria: example workflow. a**, *C. necator* N-1 chromosome 1 (8-kb bins), centered on the origin of replication. Top, balanced contacts (log10); observed/expected scores (log2), in which the secondary diagonal of the aligned arms remains; and their correlation map. Bottom, arm-expected contacts, in which each pair is compared with pairs of its own kind (on one arm, by their separation along it; on opposite arms, by their distance from the secondary diagonal); observed/arm-expected scores (log2); and their correlation map. **b**, Average balanced contacts against distance from the diagonal over the whole chromosome (blue), within arms (orange) and across arms, by distance from the secondary diagonal (green). **c**, Inter-arm enrichment (log2 observed/expected within 2 bins of the secondary diagonal) against distance from the origin, before (blue) and after (orange) arm-aware detrending. **d**, Hi-C maps of *E. coli* MG1655 (10-kb bins; balanced, log10) and inter-arm enrichment. **e**, Hi-C maps of wild type (WT) and ΔparAB mutant of B. subtilis PY79 (10-kb bins; balanced, log10), and corresponding inter-arm enrichment. **f**, *B. subtilis* PY79 Hi-C maps, 0–45 min after ParB induction (+parB), on the WT color scale. **g**, Inter-arm enrichment against distance from the origin during ParB induction. **h–n**, Example of the full workflow on P. aeruginosa PAK, shown for illustration (see **Supplementary Note 1**). **h**, *P. aeruginosa* PAK chromosome (8-kb bins), centered on the origin: balanced contacts (log10); expected, observed/expected (log2) and correlation maps, arm-expected, observed/arm-expected (log2) and correlation maps. **i**, Correlation map of *P. aeruginosa* PAK and its first eigenvector. Inset: E1 saddle plot. **j**, 3D reconstruction (pastis-NB) of *P. aeruginosa* chromosome colored by the sign of E1. **k–m**, Genomic segments with E1 > 0 (red) and E1 < 0 (blue): distance from the barycenter of the reconstruction (**k**), GC content (**l**) and transcription (**m**). One value per segment (n = 61 per set); two-sided Mann–Whitney tests. **n**, Gene Ontology (GO) terms enriched among the genes within the E1 < 0 set (n=1,631) against all 5906 genes (one-sided hypergeometric test, Benjamini–Hochberg correction).

### Supplementary tables

**Supplementary Table 1** | **Comparison of Chromosomix with ten genome browsers and analysis interfaces**. Features in seven categories (deployment, multi-dimensional file formats, sequencing and variation, viewing, analysis, interoperability and data access) are scored for Chromosomix, igv.js, JBrowse 2, HiGlass, Juicebox.js, 3D Genome Browser 2.0, WashU Epigenome Browser, Nucleome Browser, HiCognition, HiCExplorer (Galaxy server) and CoolBox. ●, supported; ◐, partial; ○, not supported or not documented. Each tool’s web address and reference are given under its name. Tools were checked against their web applications, documentation and publications in October 2026. Gosling ^54^ was not scored: it is a grammar for building visualizations rather than an end-user browser, and it draws contact maps from HiGlass tilesets, so its contact-map features are those of the HiGlass column. We also did not include the UCSC genome browser ^55^: it shows contact maps only as a track of its linear view, read from .hic files hosted at a public URL (no upload, no .cool or .mcool), so the table’s linear browsers (igv.js and JBrowse 2) already stand for it.

**Supplementary Table 2** | **File formats read by Chromosomix**. For each format: dimension (1D, 2D or 3D; –, session and catalog files), file extensions, description, the reader Chromosomix uses, how the data are rendered, and limitations.

**Supplementary Table 3** | **Analysis tasks available in Chromosomix**. For each task: dimension, inputs, outputs, the reference implementation it was compared with (**Supplementary Fig. 2 and Supplementary Table 4**), reference settings to match Chromosomix’s defaults (reference’s own default in parentheses), and task’s name in the command-line tool. *n*.*d*.: no reference implementation, or tested with synthetic data; “New in this study”: tasks introduced here. ; –: browser only.

**Supplementary Table 4** | **Comparison of Chromosomix results with reference implementations**. For 39 analyses: the reference tool and version, the dataset, the Chromosomix and reference commands, how the outputs were compared, and the verdict. Identical: the same calls and every value within float32 precision of the reference (or equal to the digits it writes). Equivalent: where the reference draws at random (pile-up controls, 3D reconstruction, IDR, overlap shuffling), when Chromosomix differs from the reference no more than the reference differs from itself across runs with different seeds. Datasets are listed with their accessions and download addresses at the end of the table; the notebook that runs every comparison is at https://chromosomix.app/validation/.

**Supplementary Table 5** | **Time and memory of genome-wide analyses on a laptop**. For 23 analyses ran locally: the data, resolution and chromosomix command, and the wall-clock time and peak resident memory of one run on a MacBook Pro 2021 (Apple M1 Pro, 10 cores, 16 GB of RAM) with Chromosomix 0.21.0. Datasets are listed with their accessions and download addresses at the end of the table. Analyses were run using the command line (CLI), Chromium (Chrome and Edge engine) 141.0.7390.37, Firefox 142.0.1 or WebKit (Safari engine) 26.0. The full notebook is available at https://chromosomix.app/laptop/.

## Notes

https://chromosomix.app/

### Competing Interest Statement

The authors have declared no competing interest.

## References

1. Lieberman Aiden, E. et al. Comprehensive mapping of long-range interactions reveals folding principles of the human genome. Science 326, 289–293 (2009).

2. Le, T. B. K., Imakaev, M. V., Mirny, L. A. & Laub, M. T. High-resolution mapping of the spatial organization of a bacterial chromosome. Science 342, 731–734 (2013).

3. Takemata, N., Samson, R. Y. & Bell, S. D. Physical and functional compartmentalization of Archaeal chromosomes. Cell 179, 165–179.e18 (2019).

4. Robinson, J. T. et al. Integrative genomics viewer. Nat. Biotechnol. 29, 24–26 (2011).

5. Diesh, C. et al. JBrowse 2: a modular genome browser with views of synteny and structural variation. Genome Biol. 24, 74 (2023).

6. Kerpedjiev, P. et al. HiGlass: web-based visual exploration and analysis of genome interaction maps. Genome Biol. 19, 125 (2018).

7. Robinson, J. T. et al. Juicebox.Js provides a cloud-based visualization system for Hi-C data. Cell Syst. 6, 256–258.e1 (2018).

8. Yu, S. et al. The 3D Genome Browser 2.0: an enhanced online platform for visualizing and analyzing 3D genome architecture. Nucleic Acids Res. 54, D48–D54 (2026).

9. Li, D., Harrison, J. K., Purushotham, D. & Wang, T. Exploring genomic data coupled with 3D chromatin structures using the WashU Epigenome Browser. Nat. Methods 19, 909–910 (2022).

10. Zhu, X. et al. Nucleome Browser: an integrative and multimodal data navigation platform for 4D Nucleome. Nat. Methods 19, 911–913 (2022).

11. Open2C et al. Cooltools: Enabling high-resolution Hi-C analysis in Python. PLoS Comput. Biol. 20, e1012067 (2024).

12. Durand, N. C. et al. Juicer Provides a One-Click System for Analyzing Loop-Resolution Hi-C Experiments. Cell Syst 3, 95–98 (2016).

13. Serizay, J., Matthey-Doret, C., Bignaud, A., Baudry, L. & Koszul, R. Orchestrating chromosome conformation capture analysis with Bioconductor. Nat. Commun. 15, 1072 (2024).

14. Wolff, J. et al. Galaxy HiCExplorer 3: a web server for reproducible Hi-C, capture Hi-C and single-cell Hi-C data analysis, quality control and visualization. Nucleic Acids Res. 48, W177–W184 (2020).

15. Langer, C. C. H., Mitter, M., Stocsits, R. R. & Gerlich, D. W. HiCognition: a visual exploration and hypothesis testing tool for 3D genomics. Genome Biol. 24, 158 (2023).

16. Jänes, J. et al. Chromatin accessibility dynamics across C. elegans development and ageing. eLife vol. 7 Preprint at 10.7554/elife.37344 (2018).

17. Flyamer, I. M., Illingworth, R. S. & Bickmore, W. A. Coolpup.py: versatile pile-up analysis of Hi-C data. Bioinformatics 36, 2980–2985 (2020).

18. Ramírez, F. et al. deepTools2: a next generation web server for deep-sequencing data analysis. Nucleic Acids Res. 44, W160–5 (2016).

19. Abdennur, N. & Mirny, L. A. Cooler: scalable storage for Hi-C data and other genomically labeled arrays. Bioinformatics 36, 311–316 (2020).

20. Servant, N. et al. HiC-Pro: an optimized and flexible pipeline for Hi-C data processing. Genome Biol. 16, 259 (2015).

21. Reiff, S. B. et al. The 4D Nucleome Data Portal as a resource for searching and visualizing curated nucleomics data. Nat. Commun. 13, 2365 (2022).

22. Luo, Y. et al. New developments on the Encyclopedia of DNA Elements (ENCODE) data portal. Nucleic Acids Res. 48, D882–D889 (2020).

23. Raney, B. J. et al. Track data hubs enable visualization of user-defined genome-wide annotations on the UCSC Genome Browser. Bioinformatics 30, 1003–1005 (2014).

24. Rao, S. S. P. et al. A 3D Map of the Human Genome at Kilobase Resolution Reveals Principles of Chromatin Looping. Cell 159, 1665–1680 (2014).

25. Imakaev, M. et al. Iterative correction of Hi-C data reveals hallmarks of chromosome organization. Nat. Methods 9, 999–1003 (2012).

26. Crane, E. et al. Condensin-driven remodelling of X chromosome topology during dosage compensation. Nature 523, 240–244 (2015).

27. Dixon, J. R. et al. Topological domains in mammalian genomes identified by analysis of chromatin interactions. Nature 485, 376–380 (2012).

28. Lioy, V. S. et al. Multiscale Structuring of the E. coli Chromosome by Nucleoid-Associated and Condensin Proteins. Cell 172, 771–783.e18 (2018).

29. Matthey-Doret, C. et al. Computer vision for pattern detection in chromosome contact maps. Nat. Commun. 11, 5795 (2020).

30. Yang, T. et al. HiCRep: assessing the reproducibility of Hi-C data using a stratum-adjusted correlation coefficient. Genome Res. 27, 1939–1949 (2017).

31. Carron, L., Morlot, J. B., Matthys, V., Lesne, A. & Mozziconacci, J. Boost-HiC: computational enhancement of long-range contacts in chromosomal contact maps. Bioinformatics 35, 2724–2729 (2019).

32. Varoquaux, N., Noble, W. S. & Vert, J.-P. Inference of 3D genome architecture by modeling overdispersion of Hi-C data. Bioinformatics 39, btac838 (2023).

33. Lesne, A., Riposo, J., Roger, P., Cournac, A. & Mozziconacci, J. 3D genome reconstruction from chromosomal contacts. Nat. Methods 11, 1141–1143 (2014).

34. Lobry, J. R. Origin of replication of Mycoplasma genitalium. Science 272, 745–746 (1996).

35. Mercier, R. et al. The MatP/matS site-specific system organizes the terminus region of the E. coli chromosome into a macrodomain. Cell 135, 475–485 (2008).

36. Livny, J., Yamaichi, Y. & Waldor, M. K. Distribution of centromere-like parS sites in bacteria: insights from comparative genomics. J. Bacteriol. 189, 8693–8703 (2007).

37. Yu, G., Wang, L.-G., Han, Y. & He, Q.-Y. clusterProfiler: an R package for comparing biological themes among gene clusters. OMICS 16, 284–287 (2012).

38. Kim, M. et al. Interplay between cohesin and RNA polymerase II in regulating chromatin interactions and gene transcription. Nat. Struct. Mol. Biol. 33, 259–274 (2026).

39. Chivukula Venkata, N. et al. Nuclear speckle-associated perispeckle networks partition active chromatin into gene expression niches. Cell Rep. 45, 117799 (2026).

40. Zou, R. S. et al. Massively parallel genomic perturbations with multi-target CRISPR interrogates Cas9 activity and DNA repair at endogenous sites. Nat. Cell Biol. 24, 1433–1444 (2022).

41. Costantino, L., Hsieh, T.-H. S., Lamothe, R., Darzacq, X. & Koshland, D. Cohesin residency determines chromatin loop patterns. Elife 9, e59889 (2020).

42. Gibcus, J. H. et al. A pathway for mitotic chromosome formation. Science 359, eaao6135 (2018).

43. Murphy, D. et al. 3D Enhancer-promoter networks provide predictive features for gene expression and coregulation in early embryonic lineages. Nat. Struct. Mol. Biol. 31, 125–140 (2024).

44. Bonev, B. et al. Multiscale 3D Genome Rewiring during Mouse Neural Development. Cell 171, 557–572.e24 (2017).

45. Czarnecki, J. et al. Large extrachromosomal replicons are widespread across bacterial lineages and show coordinated replication termination and spatial coupling with the chromosome. Nat. Commun. 17, (2026).

46. Wang, X., Brandão, H. B., Le, T. B. K., Laub, M. T. & Rudner, D. Z. Bacillus subtilis SMC complexes juxtapose chromosome arms as they travel from origin to terminus. Science 355, 524–527 (2017).

47. Bignaud, A. et al. Transcription-induced domains form the elementary constraining building blocks of bacterial chromosomes. Nat. Struct. Mol. Biol. https://doi.org/10.1038/s41594-023-01178-2 (2024) doi:10.1038/s41594-023-01178-2.

48. Bignaud, A. et al. Bacteriophage PAK_P3 genome structuration and dynamics during infection of Pseudomonas aeruginosa reveal specific interaction patterns. Sci. Adv. 12, eaef2512 (2026).

49. Chevallereau, A. et al. Next-Generation “-omics” Approaches Reveal a Massive Alteration of Host RNA Metabolism during Bacteriophage Infection of Pseudomonas aeruginosa. PLoS Genet. 12, e1006134 (2016).

50. Meneu, L. et al. Sequence-dependent activity and compartmentalization of foreign DNA in a eukaryotic nucleus. Science 387, eadm9466 (2025).

51. Marbouty, M. et al. Condensin- and replication-mediated bacterial chromosome folding and origin condensation revealed by hi-C and super-resolution imaging. Mol. Cell 59, 588–602 (2015).

52. Lioy, V. S., Junier, I., Lagage, V., Vallet, I. & Boccard, F. Distinct activities of bacterial condensins for chromosome management in Pseudomonas aeruginosa. Cell Rep. 33, 108344 (2020).

53. Le, T. B. & Laub, M. T. Transcription rate and transcript length drive formation of chromosomal interaction domain boundaries. EMBO J. 35, 1582–1595 (2016).

54. L’Yi, S., Wang, Q., Lekschas, F. & Gehlenborg, N. Gosling: A grammar-based toolkit for scalable and interactive genomics data visualization. IEEE Trans. Vis. Comput. Graph. 28, 140–150 (2022).

55. Tyner, C. et al. The UCSC Genome Browser database: 2017 update. Nucleic Acids Res. 45, D626–D634 (2017).

