## Supplemental Fig. for "Chromosomix integrates exploration and analysis of multi-dimensional chromatin data in the web browser"

**a**

| | genome | window | resol. | bins |
|---|---|---|---|---|
| **genome** | yeast, 12 Mb | whole genome | 25.6kb | 475 |
| **chromosome** | yeast, 12 Mb | chrIV | 3.2kb | 479 |
| **region** | yeast, 12 Mb | chrIV:0.7–1.5 Mb | 1.6kb | 500 |
| **locus** | yeast, 12 Mb | chrIV:1.2–1.3 Mb | 200bp | 500 |
| **genome** | chicken, 1.2 Gb | whole genome | 2.5Mb | 410 |
| **chromosome** | chicken, 1.2 Gb | chr1 | 500kb | 393 |
| **region** | chicken, 1.2 Gb | chr1:20–30 Mb | 25kb | 400 |
| **locus** | chicken, 1.2 Gb | chr1:24–25 Mb | 2kb | 500 |
| **genome** | mouse, 2.7 Gb | whole genome | 5Mb | 546 |
| **chromosome** | mouse, 2.7 Gb | chr3 | 500kb | 321 |
| **region** | mouse, 2.7 Gb | chr3:27–37 Mb | 25kb | 400 |
| **locus** | mouse, 2.7 Gb | chr3:34–35 Mb | 2kb | 500 |

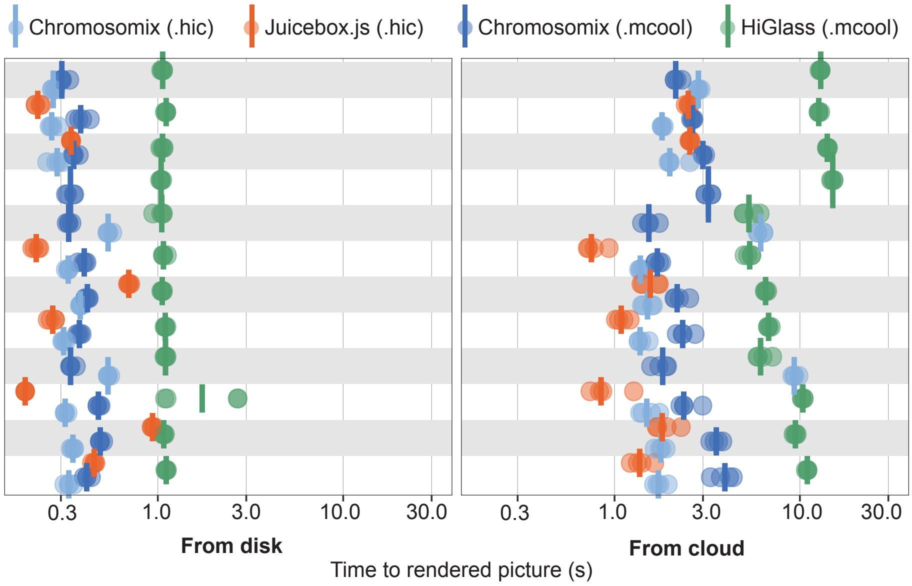


**b**

| | | genome | data type | resolution | scope |
|---|---|---|---|---|---|
| **1D** | **Peak calling, mouse (vs yapc)** | mouse, 2.7 Gb | ATAC-seq | 1bp | chr19 |
| | **Metaplot, signal, mouse (vs deepTools)** | mouse, 2.7 Gb | ATAC-seq | 1bp | genome |
| | **Interval overlap (vs bedtools)** | mouse, 2.7 Gb | ATAC-seq | 1bp | chr19 |
| | **Base composition (vs bioframe + Biopython)** | mouse, 2.7 Gb | DNA seq. | 10kb | genome |
| | **Motif search (vs seqkit)** | mouse, 2.7 Gb | DNA seq. | 1bp | chr19 |
| | **Track correlation (vs deepTools)** | mouse, 2.7 Gb | ATAC-seq | 100bp | genome |
| | **Peak calling, human (vs yapc)** | human, 3.1 Gb | ChIP-seq | 1bp | chr19 |
| | **Metaplot, signal, human (vs deepTools)** | human, 3.1 Gb | ChIP-seq | 50bp | genome |
| | **Metaplot, insulation, human (vs deepTools)** | human, 3.1 Gb | ATAC-seq | 10kb | chr19 |
| **2D** | **Diamond insulation, mouse (vs cooltools)** | mouse, 2.7 Gb | Hi-C | 10kb | genome |
| | **Directionality index (vs domaincaller)** | mouse, 2.7 Gb | Hi-C | 50kb | genome |
| | **Compartments (vs cooltools)** | mouse, 2.7 Gb | Hi-C | 100kb | genome |
| | **P(s), yeast 800 bp (vs cooltools)** | yeast, 12Mb | micro-C | 800bp | genome |
| | **P(s), mouse 10 kb (vs cooltools)** | mouse, 2.7 Gb | Hi-C | 10kb | genome |
| | **Loops calling (vs cooltools)** | mouse, 2.7 Gb | Hi-C | 10kb | genome |
| | **Loops detection (vs chromosight)** | yeast, 12Mb | micro-C | 800bp | genome |
| | **Reproducibility (vs hicrep)** | chicken, 1.2 Gb | Hi-C | 100kb | genome |
| | **Coverage (vs cooltools)** | mouse, 2.7 Gb | Hi-C | 10kb | genome |
| | **Virtual 4C (vs cooltools)** | mouse, 2.7 Gb | Hi-C | 10kb | genome |
| | **Aggregate peak analysis, mouse (vs coolpuppy)** | mouse, 2.7 Gb | Hi-C | 10kb | genome |
| | **Aggregate peak analysis (vs chromosight)** | mouse, 2.7 Gb | Hi-C | 10kb | genome |
| | **Upsampling (vs Boost-HiC)** | mouse, 2.7 Gb | Hi-C | 100kb | chr1 |
| | **Diamond insulation, human (vs cooltools)** | human, 3.1 Gb | Hi-C | 10kb | chr19 |
| | **Aggregate peak analysis, human (vs coolpuppy)** | human, 3.1 Gb | Hi-C | 10kb | chr19 |
| **3D** | **3D reconstruction (vs pastis)** | yeast, 12Mb | micro-C | 12.8kb | genome |

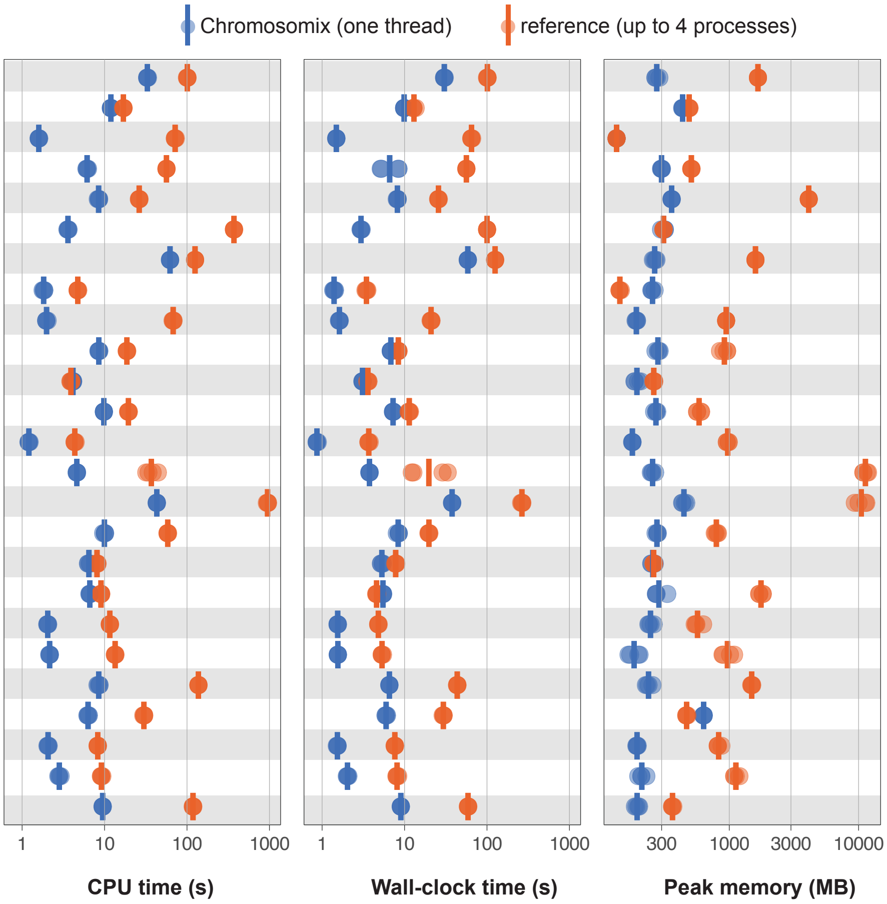


**c**

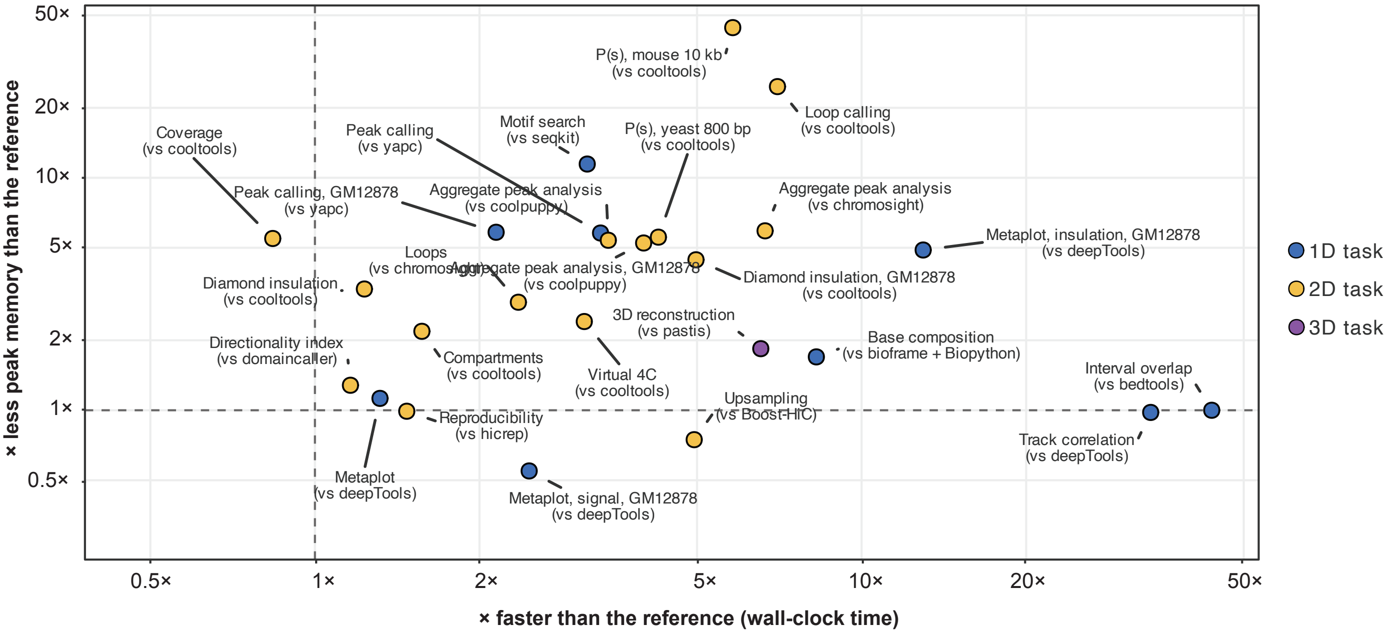

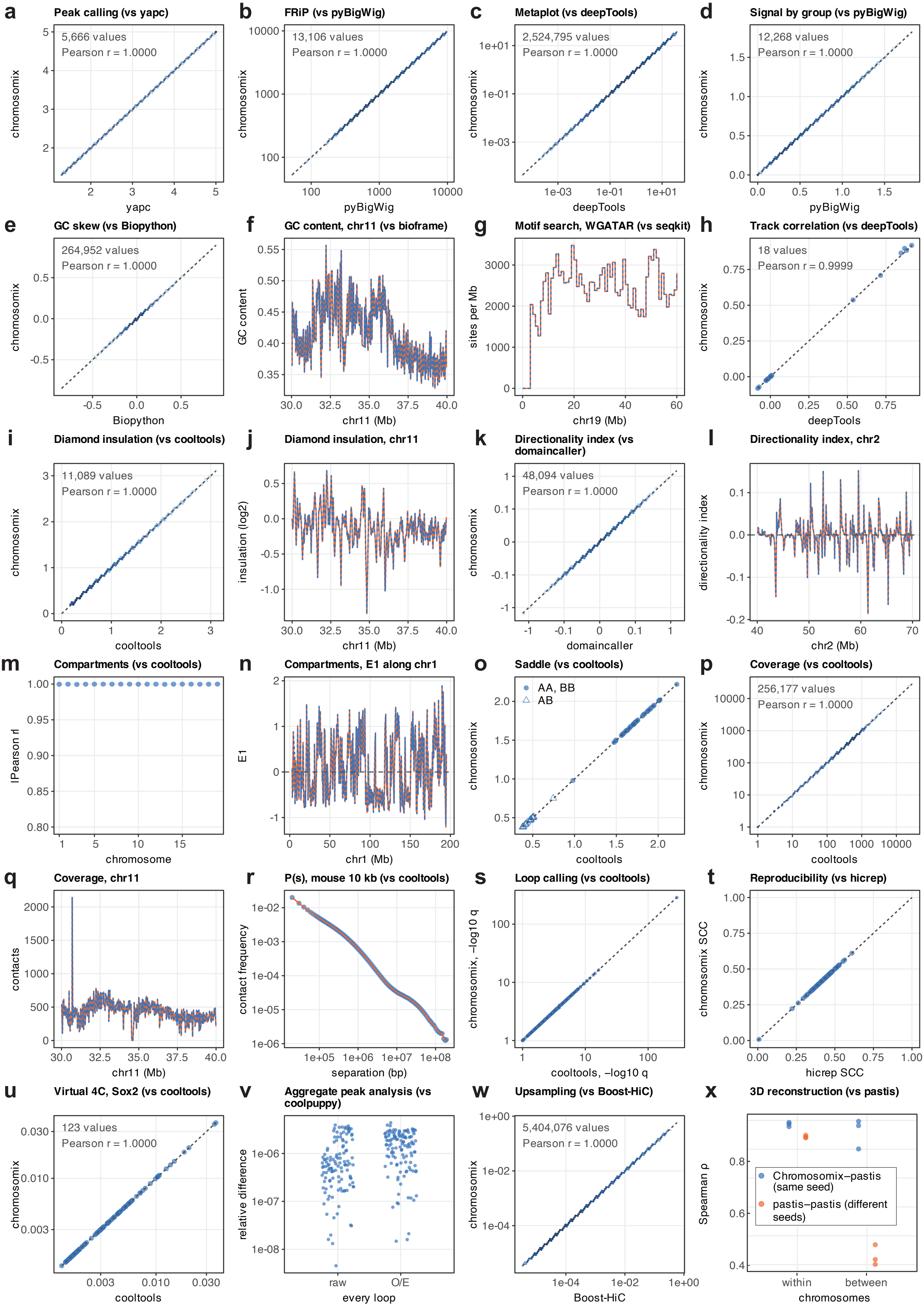

a
Peak calling (vs yapc)
5,666 values
Pearson r = 1.0000
chromosomix
5 4 3 2
2 3 4 5
yapc

b
FRiP (vs pyBigWig)
13,106 values
Pearson r = 1.0000
chromosomix
10000 1000 100
100 1000 10000
pyBigWig

c
Metaplot (vs deepTools)
2,524,795 values
Pearson r = 1.0000
chromosomix
1e+01 1e-01 1e-03
1e-03 1e-01 1e+01
deepTools

d
Signal by group (vs pyBigWig)
12,268 values
Pearson r = 1.0000
chromosomix
1.5 1.0 0.5 0.0
0.0 0.5 1.0 1.5
pyBigWig

e
GC skew (vs Biopython)
264,952 values
Pearson r = 1.0000
chromosomix
0.5 0.0 -0.5
-0.5 0.0 0.5
Biopython

f
GC content, chr11 (vs bioframe)
GC content
0.55 0.50 0.45 0.40 0.35
30.0 32.5 35.0 37.5 40.0
chr11 (Mb)

g
Motif search, WGATAR (vs seqkit)
sites per Mb
3000 2000 1000 0
0 20 40 60
chr19 (Mb)

h
Track correlation (vs deepTools)
18 values
Pearson r = 0.9999
chromosomix
0.75 0.50 0.25 0.00
0.00 0.25 0.50 0.75
deepTools

i
Diamond insulation (vs cooltools)
11,089 values
Pearson r = 1.0000
chromosomix
3 2 1 0
0 1 2 3
cooltools

j
Diamond insulation, chr11
insulation (log2)
0.5 0.0 -0.5 -1.0
30.0 32.5 35.0 37.5 40.0
chr11 (Mb)

k
Directionality index (vs domaincaller)
48,094 values
Pearson r = 1.0000
chromosomix
1 0.1 0 -0.1 -1
-1 -0.1 0 0.1 1
domaincaller

l
Directionality index, chr2
directionality index
0.1 0.0 -0.1 -0.2
40 50 60 70
chr2 (Mb)

m
Compartments (vs cooltools)
|Pearson r|
1.00 0.95 0.90 0.85 0.80
1 5 10 15
chromosome

n
Compartments, E1 along chr1
E1
2 1 0 -1
0 50 100 150 200
chr1 (Mb)

o
Saddle (vs cooltools)
AA, BB
AB
chromosomix
2.0 1.5 1.0 0.5
0.5 1.0 1.5 2.0
cooltools

p
Coverage (vs cooltools)
256,177 values
Pearson r = 1.0000
chromosomix
10000 1000 100 10 1
1 10 100 1000 10000
cooltools

q
Coverage, chr11
contacts
2000 1500 1000 500 0
30.0 32.5 35.0 37.5 40.0
chr11 (Mb)

r
P(s), mouse 10 kb (vs cooltools)
contact frequency
1e-02 1e-03 1e-04 1e-05 1e-06
1e+05 1e+06 1e+07 1e+08
separation (bp)

s
Loop calling (vs cooltools)
chromosomix, −log10 q
100 10 1
1 10 100
cooltools, −log10 q

t
Reproducibility (vs hicrep)
chromosomix SCC
1.00 0.75 0.50 0.25 0.00
0.00 0.25 0.50 0.75 1.00
hicrep SCC

u
Virtual 4C, Sox2 (vs cooltools)
123 values
Pearson r = 1.0000
chromosomix
0.030 0.010 0.003
0.003 0.010 0.030
cooltools

v
Aggregate peak analysis (vs coolpuppy)
relative difference
1e-06 1e-07 1e-08
raw O/E
every loop

w
Upsampling (vs Boost-HiC)
5,404,076 values
Pearson r = 1.0000
chromosomix
1e+00 1e-02 1e-04
1e-04 1e-02 1e+00
Boost-HiC

x
3D reconstruction (vs pastis)
Spearman ρ
0.8 0.6 0.4
Chromosomix−pastis (same seed)
pastis−pastis (different seeds)
within between
chromosomes

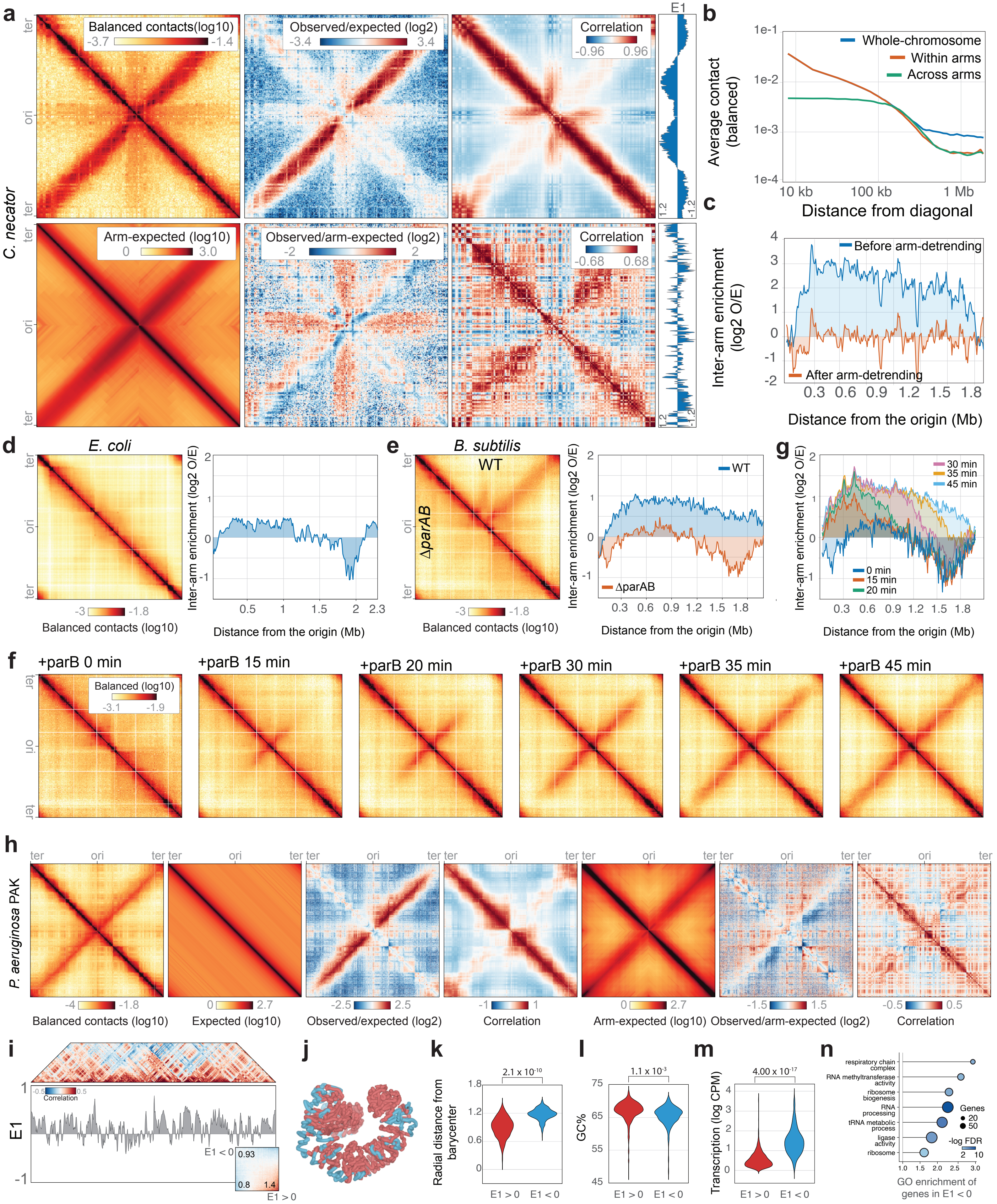


a
C. necator
ter
ori
ter
Balanced contacts(log10)
-3.7
-1.4
Observed/expected (log2)
-3.4
3.4
Correlation
-0.96
0.96
E1
1.2
-1.2
ter
ori
ter
Arm-expected (log10)
0
3.0
Observed/arm-expected (log2)
-2
2
Correlation
-0.68
0.68
1.2
-1.2
b
Average contact (balanced)
1e-1
1e-2
1e-3
1e-4
Whole-chromosome
Within arms
Across arms
10 kb
100 kb
1 Mb
Distance from diagonal
c
Inter-arm enrichment (log2 O/E)
4
3
2
1
0
-1
-2
Before arm-detrending
After arm-detrending
0.3
0.6
0.9
1.2
1.5
1.8
Distance from the origin (Mb)
d
E. coli
ter
ori
ter
-3
-1.8
Balanced contacts (log10)
Inter-arm enrichment (log2 O/E)
2
1
0
-1
0.5
1
1.5
2
2.3
Distance from the origin (Mb)
e
B. subtilis
WT
ΔparAB
ter
ori
ter
-3
-1.8
Balanced contacts (log10)
Inter-arm enrichment (log2 O/E)
2
1
0
-1
WT
ΔparAB
0.3
0.6
0.9
1.2
1.5
1.8
Distance from the origin (Mb)
g
Inter-arm enrichment (log2 O/E)
2
1
0
-1
30 min
35 min
45 min
0 min
15 min
20 min
0.3
0.6
0.9
1.2
1.5
1.8
Distance from the origin (Mb)
f
+parB 0 min
+parB 15 min
+parB 20 min
+parB 30 min
+parB 35 min
+parB 45 min
ter
ori
ter
Balanced (log10)
-3.1
-1.9
h
P. aeruginosa PAK
ter
ori
ter
-4
-1.8
Balanced contacts (log10)
ter
ori
ter
0
2.7
Expected (log10)
ter
ori
ter
-2.5
2.5
Observed/expected (log2)
ter
ori
ter
-1
1
Correlation
ter
ori
ter
0
2.7
Arm-expected (log10)
ter
ori
ter
-1.5
1.5
Observed/arm-expected (log2)
ter
ori
ter
-0.5
0.5
Correlation
i
E1
1
-1
-0.5
0.5
Correlation
E1 < 0
0.93
0.8
1.4
E1 > 0
j
k
Radial distance from barycenter
1.8
1.2
0.6
0
$2.1 \times 10^{-10}$
E1 > 0
E1 < 0
l
GC%
75
65
55
45
$1.1 \times 10^{-3}$
E1 > 0
E1 < 0
m
Transcription (log CPM)
4
3
2
1
0
$4.00 \times 10^{-17}$
E1 > 0
E1 < 0
n
respiratory chain complex
RNA methyltransferase activity
ribosome biogenesis
RNA processing
tRNA metabolic process
ligase activity
ribosome
Genes
20
50
-log FDR
2
10
1.0
1.5
2.0
2.5
3.0
GO enrichment of genes in E1 < 0
